# Autoxitus, a cellular homeostasis process that secretes autophagosomes via recycling endosomes

**DOI:** 10.64898/2026.12.22.776013

**Authors:** Shady Amr, Christian Münch

## Abstract

Autophagy targets damaged cellular components to lysosomes for degradation. Recent studies have uncovered an additional role for components of the autophagy machinery in an unconventional secretory pathway called secretory autophagy. This pathway utilizes the exosomal route via multivesicular bodies (MVBs) to facilitate the unconventional secretion of cytosolic proteins and autophagic cargo receptors^1–3^. Here, we report a quality control mechanism that reroutes autophagosomes for secretion through recycling endosomes, bypassing the conventional autophagic lysosomal degradation pathway. Using quantitative proteomics and organelle reporter assays, we identified that autophagosomes containing mitochondria are secreted in an mitophagy-dependent manner in response to mitochondrial stress. This process relies on recycling endosomes rather than multivesicular bodies (MVBs) and thus is not mediated by secretory autophagy. Autophagosomes are sequestered in RAB11-positive vesicles and transported to the plasma membrane in a KIF13A, myosin, and exocyst complex-dependent manner. Interestingly, we observed this secretory pathway, which we call autoxitus for self exitus, for both bulk and selective autophagy under normal and stressed conditions, indicating that autoxitus is a generalized mechanism for autophagosome secretion, independent of cargo. Autoxitus occurred at basal conditions, independent of the availability of degradative capacity by autophagy. In summary, we identified autoxitus, a quality control pathway that expels damaged cellular material through secretion via the endosomal compartment under both basal and stress conditions.

## Main

Cells continuously adjust the balance between degradation and synthesis of their components to sustain vitality and health. Autophagy – “self-eating” – is an evolutionary conserved intracellular process by which damaged or superfluous cellular components are degraded through delivery of such components to lysosomes^4,5^. Recent studies have revealed that the autophagy machinery contributes to the unconventional secretion of various cytosolic proteins^6–11^, damaged mitochondria^12^, autophagy components, and autophagic cargo^2,13^. This process occurs through the fusion with multivesicular bodies (MVBs) followed by secretion without vesicular protection^2,9,10,13^. This process, called secretory autophagy, occurs largely independent of autophagosome-lysosome fusion, indicating that autophagy and secretory autophagy largely operate separately of each other^10,12,13^.

We explored to what extend secretion of (mitochondrial) proteins may occur during mitochondrial proteotoxic stress. Treatment with gamitrinib-triphenylphosphonium (GTPP), a mitochondrial HSP90 inhibitor, causes mitochondrial protein misfolding^14^, blocks mitochondrial import^15^, and subsequently initiates mitophagy^16^ (Extended Data Fig.1a-c).

### Mitochondrial stress leads to mitochondrial secretion

To investigate the impact of mitochondrial proteostasis perturbation on cell composition and secretion, we performed whole-cell proteome and secretome analyses by quantitative mass spectrometry and mapped the organelle-specific proteome abundances (Fig.1a). The cellular proteome showed a small significant decrease in mitochondrial proteome levels when compared to other organelles, suggesting a specific removal of mitochondria (Extended Data Fig.1d and Supplementary Table 1). Strikingly, secretome analysis revealed a significant extracellular enrichment of the mitochondrial proteome but not of other organelles (Fig.1b, Extended Data Fig.1e and Supplementary Table 2), suggesting that the loss of mitochondrial mass in cells may be due to secretion. Notably, we observed a significant decrease in exosomal markers and a significant increase in secreted autophagy markers (Extended Data Fig.1f, g), while secreted lysosome markers, such as LAMP1 and LAMP2, remained unchanged (Extended Data Fig.1h). To rule out that the secretion of the mitochondrial proteome was due to cell death rather than an active secretion process, we performed of Annexin V and Propidium iodide (PI) staining, which showed no apparent increase in apoptosis or necrosis, indicating that the increased mitochondrial proteome secretion was not due to cell death (Extended Data Fig.1i). Additionally, we evaluated co-treatment with Necrostatin, Z-DEVD-FMK, or Y-27632 inhibitors, which block necroptosis, apoptosis, and necrosis pathways, respectively and found no significant effects on mitochondrial proteome secretion (Extended Data Fig.1j and Supplementary Table 3).

Next, we investigated whether the secreted mitochondrial proteins are enclosed in vesicles and whether these vesicles contain only mitochondrial proteins or complete mitochondria including the mitochondrial genome. We conducted proteinase K and DNase I protection assays on conditioned media after GTPP treatment (Fig.1c). Upon proteinase K treatment, we detected mitochondrial protein markers, indicating that the secreted mitochondrial proteins are enclosed and protected within membrane vesicles (Fig.1d). To assess whether mitochondrial DNA was present within the vesicles, we treated the extracellular vesicles (EVs) with DNase I and performed rolling circle PCR using three primers targeting the mitochondrial genome^17^. This analysis confirmed the presence of full mitochondrial DNA in the secreted vesicles (Fig.1e). Additionally, quantitative PCR showed an enrichment of mitochondrial genes (MT-RNR2, MT-CO1, MT-ND5) following GTPP treatment (Fig.1f). These experiments indicate an active secretion mechanism that operates independently of cell death to selectively export mitochondria-containing vesicles (MCVs), but not other organelles, in response to mitochondrial stress.

To validate the MCVs secretion in an orthogonal manner and to facilitate quantification, we set up a reporter assay in HeLa cells, which are made mitophagy-competent by expressing the mitophagy-component E3 ligase Parkin (HeLa/PRKN)^18^, by expressing nanoluciferase fused to a mitochondrial targeting signal (MTS) (Fig.1g, Extended Data Fig.1k, l, m). We then investigated mitochondrial secretion upon various mitochondrial misfolding or depolarisation stresses, and compared to thapsigargin treatment, which elicits ER stress and does not induce mitophagy. The luciferase assay showed that mitochondrial secretion is triggered specifically by mitochondrial stresses, not by ER stress (Fig.1h), confirmed by monitoring the same conditions using quantitative secretome proteomics (Extended Data Fig.1n and Supplementary Table 4). To evaluate whether mitochondrial secretion occurs across different cell lines and species, we generated human U2OS and monkey COS-7 cell lines expressing the MTS-nanoluciferase reporter (Extended Data Fig.1o). The MTS-nanoluciferase assay and quantitative secretome proteomics showed mitochondrial secretion in response to mitochondrial stress (Fig.1i, Extended Data Fig.1p, q and Supplementary Table 5, 6), confirming that mitochondrial secretion is conserved across different cell lines and species and is triggered specifically by mitochondrial stress. Moreover, the secretion of autophagy markers alongside mitochondrial proteome suggested a functional role for autophagy in facilitating mitochondrial secretion.

### Mitochondrial secretion requires the autophagy machinery

Next, we further investigated the role of autophagy in mitochondrial secretion. To assess whether the secreted MCVs contained autophagosome markers, we purified and fractionated EVs following mitochondrial stress. After isolating total EVs from GTPP-treated cells, we further separated them using an iodixanol gradient. The mitochondrial protein markers (LONP1, HSP60, TOMM20) were primarily found to co-fractionate with autophagosome markers (cleaved LC3BII and p62) in fractions 6 and 7, indicating that the secreted vesicles are mitochondrial-enriched autophagosomes (Fig.2a, b). We then examined whether blocking autophagosome-lysosome fusion with Bafilomycin A1 would affect mitochondria secretion (Fig.2c). Interestingly, we observed a significant increase in mitochondria secretion when cells were co-treated with BafA1 (Fig.2d and Supplementary Table 7). Comparable patterns were observed for autophagy markers (Fig.2e, Extended Data Fig.2a) across different cell lines (Fig.2f), and when inducing bulk autophagy by the mTOR inhibitor Torin 1 and BafA1 co-treatment (Extended Data Fig.2b). These findings demonstrated that inhibiting autophagosome-lysosome fusion enhanced mitochondrial secretion in response to mitochondrial stress. Thus, flux through autoxitus and autophagy provides alternative yet functionally connected pathways for autophagosomes.

To investigate the requirement of the upstream mitophagy machinery for the observed mitochondrial secretion, we inhibited mitochondrial fragmentation, which is required for mitophagy^18^, using DMNL1 knock-out or the MIDIVI-1 inhibitor, or blocked autophagy initiation and marking mitochondria for mitophagic degradation^18,19^ by knock-out of the required kinases BECN1 or PINK1. For all conditions, we observed a significant reduction in the secretion of mitochondria (Fig.2g-j, Extended Data Fig.2c-e and Supplementary Table 8-11). When increasing mitophagy by overexpressing Parkin, we observed significantly increased secretion of mitochondria (Fig.2k and Supplementary Table 12). Taken together, these findings show that the mitophagy machinery is required for the section of mitochondrial-enriched autophagosomes. This secretion is influenced by the fusion of autophagosomes with lysosomes, where the secreted mitochondrial-enriched autophagosomes diverge from their degradative route before lysosomal fusion, indicating an alternative pathway for mitigating cellular stress during mitophagy induction.

### Autophagosome secretion requires RAB11 recycling endosome

Several studies have highlighted the role of the exosomal pathway, mediated by multivesicular bodies (MVBs), for the secretion of specific proteins and components by secretory autophagy^2,9,10,13^. To investigate whether this pathway also mediates the secretion of mitochondria-enriched autophagosomes observed in our experiments (Fig.1 and 2), we disrupted various components of the exosomal pathway and analyzed the effects on mitochondrial secretion by secretome profiling (Extended Data Fig.3a). Disruption of MVB trafficking to the plasma membrane by knocking out two essential genes, RAB27A or RAB8A ^20–24^, resulted in a significantly decreased secretion of the exosomal marker CD9 (Extended Data Fig.3b and Supplementary Table 13), as expected. However, mitochondrial secretion remained notably unaffected when compared to GTPP-treated wild-type cells (Extended Data Fig.3c). Similar findings were obtained by disrupting the fusion of MVBs with the plasma membrane by knocking out the v-SNARE SEC22B^8,25–27^ (Extended Data Fig.3d, e and Supplementary Table 14). Notably, co-treatment with GW4869, an nSMase2 inhibitor that blocks MVB formation and is essential for exosome secretion and secretory autophagy^9,13,28–30^, caused significantly enhanced mitochondrial secretion when compared to GTPP treatment alone. Additionally, we observed an increased secretion of the autophagosome markers MAPLC3B and GABARAP (Extended Data Fig. 3f and Supplementary Table 15). Together, these findings suggest that mitochondria-containing autophagosomes are secreted via an alternative pathway distinct from the conventional secretory autophagy/exosomal pathway.

**Fig. 1:**
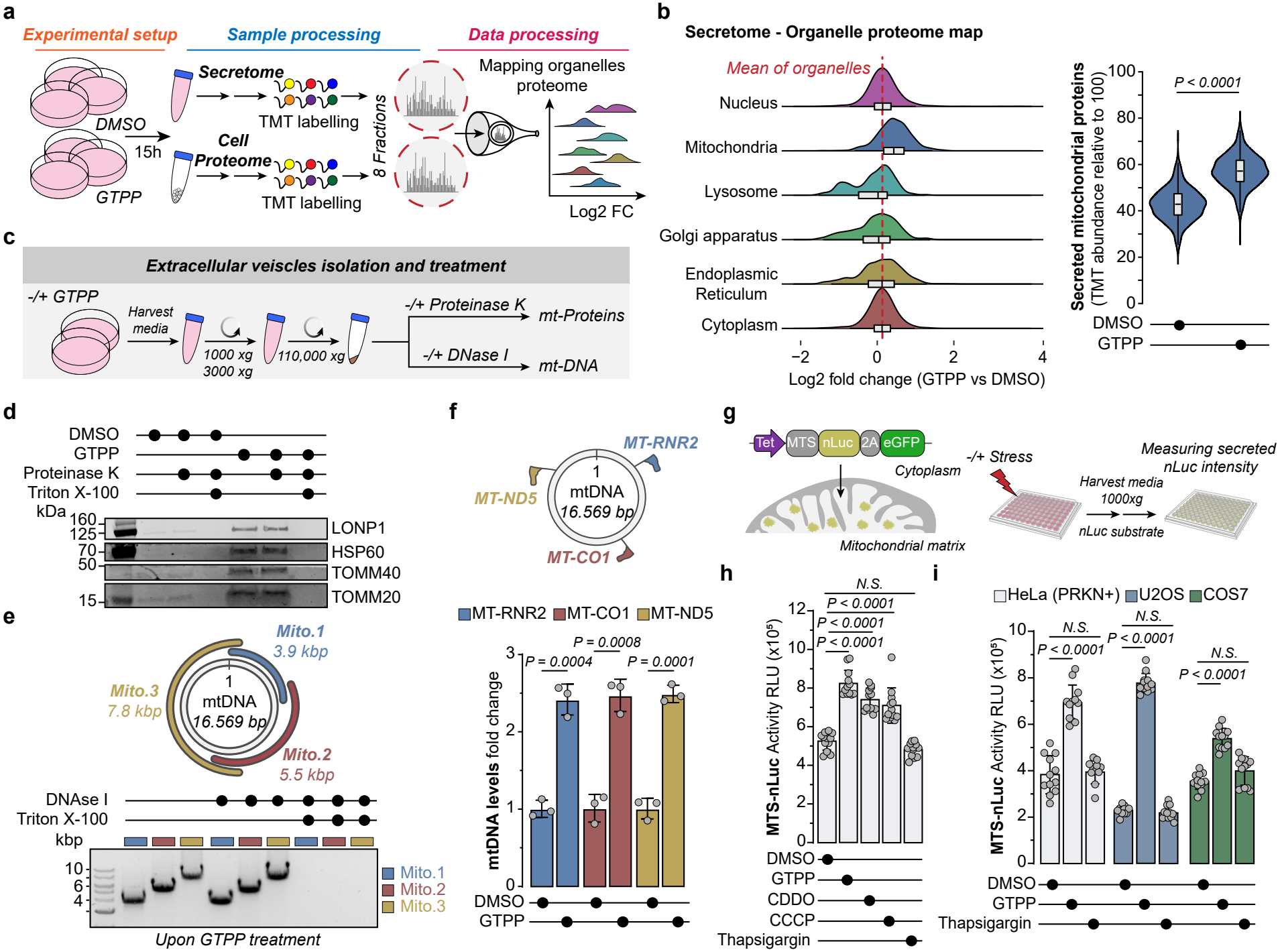
Mitochondrial stress triggers secretion of mitochondria from cells **a**, Experimental design of the secretome and whole-cell proteome analyzed by quantitative proteomics upon control treatment or inhibition of mitochondrial HSP90 by GTPP. **b**, Mean values of secretome data mapped separately for organellar (left) and mitochondrial (right) proteomes (n=3 biologically replicates). P-values were calculated using a two-tailed unpaired Student’s t-test. **c**, Experimental design for the isolation of extracellular vesicles after GTPP treatment for 15 hours, followed by proteinase K and DNase I treatment to evaluate whether the vesicles contain mitochondrial DNA and are protected by membranes. **d**, Immunoblots displaying the specified mitochondrial outer membrane (TOMM20 and TOMM40) and matrix (LONP1 and HSP60) proteins from isolated vesicles, treated with or without proteinase K and/or Triton X-100. **e**, Schematic showing the positions of three amplicons covering mitochondrial DNA (top) and gel electrophoresis of the amplicons from isolated vesicles, treated with or without DNAse I and/or Triton X-100. **f**, Representative schematic showing the locations of three mitochondrial genes (MT-ND5, MT-RNR2, MT-CO1) in the mitochondrial genome (mtDNA, top), along with bar plots representing the mean relative DNA levels of these mitochondrial genes upon GTPP treatment (bottom, n=3 biologically replicates). P-values were calculated using a two-tailed unpaired Student’s t-test. **g**, Schematic representation of the MTS-nanoluciferase reporter construct and the experimental setup using conditioned media from treated cells. **h**, Bar interval plot showing MTS-nanoluciferase intensity, with a mean comparison from conditioned media of treated HeLa cells expressing Parkin (PRKN) and the MTS-nanoluciferase exposed to indicated treatment for 15 hours (n=12 biologically replicates). **i**, Bar interval plot showing MTS-nanoluciferase intensity with a mean comparison of conditioned media from different cell lines (HeLa/PRKN, COS-7, and U2OS) treated with GTPP and thapsigarin for 15 hours (n=12 biologically replicates). P-values for MTS-nanoluciferase assays were calculated using one-way ANOVA with Dunnett’s multiple comparisons test against the control. All error bars represent mean ± s.d. N.S.: non significant.

Beyond their established role in recycling membrane proteins, recycling endosomes are also implicated in vesicle secretion^31–34^. This prompted us to explore whether recycling endosomes may mediate the observed autophagosome secretion (Fig.3a). The Rab GTPase RAB11 is a key marker of the recycling endosome and plays a critical role in its function^31,32,35–38^. Microscopy of cells ectopically expressing HA-tagged RAB11 upon mitochondrial stress showed the expected HA-RAB11A colocalization with the endosome marker CD71 (transferrin receptor)^39,40^ (Extended Data Fig.3g). Strikingly, we observed co-localization of mitochondria with HA-RAB11A (Fig.3b). Notably, the combination of GTPP and BafA treatment led to the formation of enlarged, RAB11-positive recycling endosomes containing multiple mitochondria, aligning with our findings of mitochondrial proteome enrichment under BafA co-treatment. Furthermore, transmission electron microscopy (TEM) confirmed the presence of enlarged vesicles containing damaged, mitochondria-rich autophagosomes (Extended Data Fig. 3h). CD71 staining verified the localization of mitochondria within the recycling endosomal compartment (Extended Data Fig. 3i). Consistently, secretome profiling of RAB11A knock-out cells revealed a significant decrease in mitochondrial secretion during mitochondrial stress (Fig.3c, Extended Data Fig.3j and Supplementary Table 16, 17), indicating an essential role of RAB11A in mitochondrial secretion. Since we had observed an increase in mitochondrial secretion when blocking autophagosome-lysosome fusion (Fig.2e), we next tested whether the inverse was true and blocking mitochondria secretion via recycling endosome increased autophagosome flux to lysosomes. Indeed, mitophagy flux to the lysosome increased over two-fold in RAB11 knock-out cells when inducing mitophagy (Fig.3d, Extended Data Fig.3k). This indicated that the flux through mitoxitus and mitophagy are inversely related and that the observed secretion of mitochondria was not due to limited degradative capacity in mitophagy, since higher mitophagy flux was achievable when preventing mitoxitus. In addition, the large increase in flux to the lysosome in RAB11 knock-out cells suggested that a large fraction of autophagosomes undergo secretion rather than degradation.

Kinesin-3 family motor protein 13A (KIF13A) is required for recycling endosome synthesis and trafficking^41–43^. Consistent with the findings upon RAB11 knock-out, depletion of KIF13A resulted in a significant decrease in mitochondrial secretion upon mitochondrial stress, along with an increase in mitophagy flux (Fig.3e, f and Supplementary Table 18). Given that RAB11 regulates the slow recycling pathway, we also explored the possible role of the RAB4A-mediated rapid recycling pathway in autophagosome secretion^35,44^. However, RAB4A depletion did not affect mitochondrial secretion, suggesting that autophagosome secretion is mediated by the RAB11 slow recycling pathway (Extended Data Fig.3l and Supplementary Table 19).

Our findings identify a RAB11- and KIF13A-dependent recycling endosome pathway responsible for secreting mitochondria-enriched autophagosomes, which we suggest to name “mitoxitus.” This process relies on the upstream autophagy machinery and exhibits an inverse correlation with degradative autophagy in that decreased mitophagy levels (autophagosome-lysosome fusion) lead to increased mitoxitus, and vice versa. Inhibiting autophagosome-lysosome fusion enhances mitoxitus via recycling endosomes, accommodating mitoxitus-destined autophagosomes, ultimately forming specialized vesicles we call “recyclautosomes”.

### The recycling endosomal pathway mediates autophagosome secretion

Having observed that autoxitus is carried out via recycling endosomes, we next investigated the molecular machinery of transport to and fusion with the plasma membrane (Fig.4a). Consistent with previous studies showing that recycling endosomes utilize the MYOV myosin motor for transport to the plasma membrane^35,45,46^, we observed significantly reduced mitochondria secretion when depleting different MYOV motor isoforms (Fig.4b and Supplementary Table 20). In addition, we observed that depletion of RAB11FIP2, an adaptor protein that links RAB11A to the MYOV motor^45–48^, caused a significant decrease in mitochondria secretion (Fig.4c and Supplementary Table 21). Blocking mitoxitus by depletion of MYOV or RAB11FIP2 caused a significant increase in mitophagy flux (Extended Data Fig.4a, b), as was observed upon RAB11 or KIF13A-depletion (Fig3d, f).

To identify the docking and fusion machinery responsible for the trafficking of the recyclautosome to the plasma membrane (Fig.4d), we examined the exocyst complex, which is known to mediate the trafficking of recycling endosomes to the plasma membrane^31,32,35,43^. Depletion of the exocyst complex components EXOC1 or EXOC6 led to a significant decrease in mitoxitus flux after mitochondrial perturbation (Fig.4e, f, Extended Data Fig. 4d and Supplementary Table 22), indicating that the exocyst complex mediated membrane fusion during mitoxitus. Recycling endosome fusion with the plasma membrane relies on v-SNAREs, such as vesicle-associated membrane proteins (VAMPs)^49,50^ and t-SNAREs, such as syntaxins (STXs)^51–54^ and SNAP23^50,55,56^. Evaluating fusion factors required for mitoxitus, we identified VAMPs (1/2/3/5), the t-SNAREs STX2 and STX4, and SNAP23, as critical mediators for the docking and fusion of recyclautosome to the plasma membrane (Fig.4g-i and Supplementary Table 23-25). As observed for other conditions that prevent mitoxitus, depletion of any of the identified mitoxitus fusion factors significantly increased mitophagy flux (Extended Data Fig.4e, f, g). Our findings reveal that mitoxitus relies on MYOV and RAB11FIP2 for transport, as well as the exocyst complex, VAMP1, 2, 3, 5, STX2, 4, and SNAP23 for fusion with the plasma membrane. Collectively, this indicates that recyclautosomes follow the same pathway as recycling endosomes before the secretion of mitoxitus-autophagosomes.

### Autoxitus is activated during both selective and bulk autophagy processes

The secretion of autophagosomes via autoxitus would not inherently be limited to mitophagy. Thus, we next investigated whether the observed autoxitus secretion pathway also applies to autophagosomes arising from bulk or other selective autophagy pathways. We established cell lines expressing nanoluciferase reporters labeling peroxisomes, the endoplasmic reticulum, or fused to MAPLC3B to track their secretion via pexoxitus, ERxitus, and autoxitus, respectively (Fig.5a, b, Extended Data Fig.5a). In addition, we prepared matching autophagy flux reporters cell lines. Treatment with the mTORC1 inhibitor Torin1 significantly increased autophagy flux in all three systems (Fig.5c). Concurrently, we observed a significant increase in secretion of the autophagic cargo (Fig.5d), indicating that autophagosomes generated by these different autophagy pathways are secreted by autoxitus. The respective autoxitus flux was significantly increased when preventing autophagosome-lysosome fusion, as we had observed for mitoxitus (Fig. 2e). To determine whether secretion occurred through the same machinery as for mitoxitus, we depleted the two critical mediators RAB11A or EXOC6 (Extended Data Fig.5b, 4d). Both at basal conditions and when inducing autophagy by Torin1, loss of RAB11A or EXOC6 prevented autoxitus flux (Fig.5e). Similarly, the interplay with autophagic flux was consistent across autophagosomes of different origins. Consequently, blocking the autoxitus pathways results in an upregulation of the compensatory respective autophagy fluxes (Fig.5f). Moreover, as expected, the cargo from each of the three autophagy pathways colocalized with RAB11A vesicles following Torin 1 treatment and recyclautosomes were observed when autophagy flux was blocked using BafA (Extended Data Fig.5c-e). Thus, secretion of autophagosomes via autoxitus was broadly conserved across autophagy pathways. These findings suggest that selective and bulk autoxitus function as alternative pathways to selective and bulk autophagy, playing a key role in cellular quality control by eliminating damaged or unwanted organelles.

**Fig. 2:**
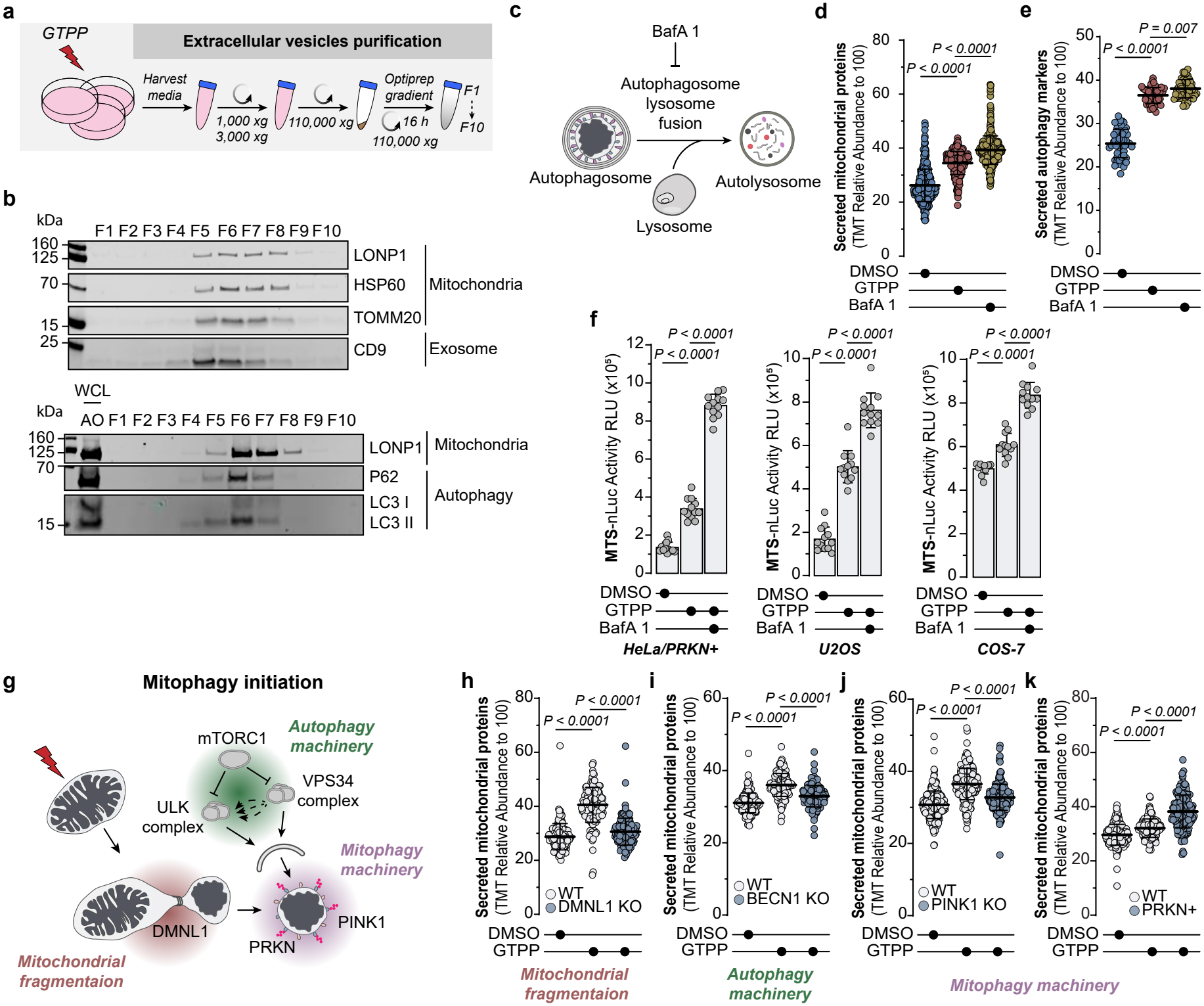
Mitochondrial secretion requires the core autophagy machinery **a**, Scheme of the experimental design for the isolation and purification of extracellular vesicles (EVs) using an OptiPrep gradient. Ten EV fractions (F1-10) were collected and subsequently pelleted for further analysis. **b**, Immunoblots of the EV fractions, showing the endogenous levels of secreted mitochondria, autophagy, and exosome markers. **c**, Illustration of the autophagosome-lysosome fusion process and the inhibitory effect of Bafilomycin A1 (BafA1). **d, e**, Scatter plot illustrating quantitative proteomics data of individual proteins for the secretome analysis, shown for the mitochondrial proteome (d) and autophagy machinery components (e) after 15 hours of GTPP treatment and GTPP co-treatment with BafA1, compared to DMSO (n=3 biologically replicates). **f**, Bar interval plot quantifying MTS-nanoluciferase intensity from conditioned media obtained from the indicated cell lines after control, GTPP, or GTPP and BafA1 treatment (n=12 biologically replicates). **g**, Schematic representation illustrating essential mitophagy components. Pharmacological or genetic tools used for the selective disruption of specific steps are indicated. **h - k**, Scatter plots showing mitochondrial proteins of secretome proteomics analyses in PRKN-expressing HeLA cells containing various knockouts (DMNL11, BECN1, PINK1) or HeLa cells with or without PRKN expression (k) (n = 3 biological replicates in h, n = 2 biological replicates in i-k). All P-values were calculated using a one-way ANOVA with Tukey’s multiple comparisons test, unless indicated otherwise. All error bars represent mean ± s.d.

**Fig. 3:**
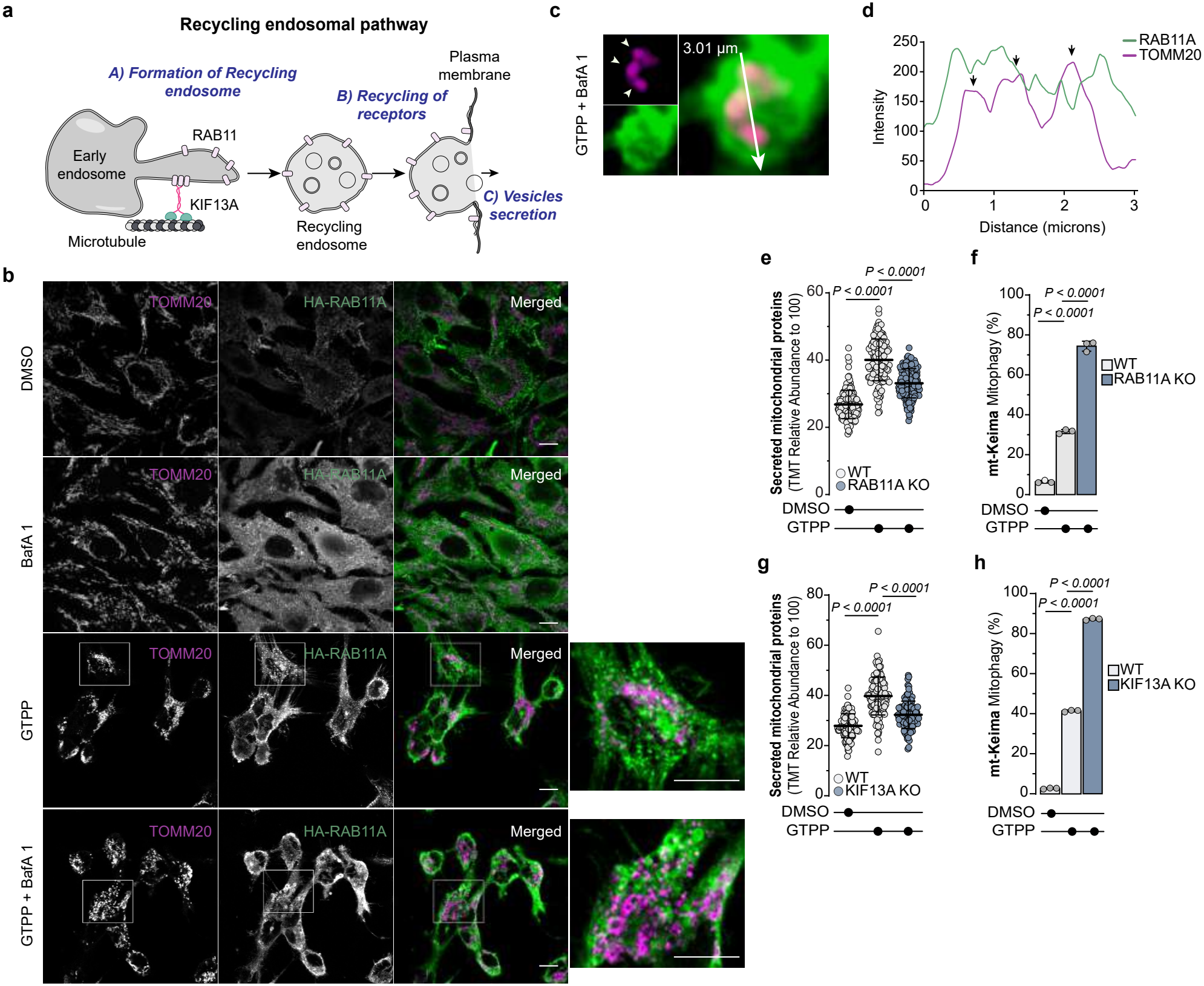
Autophagosome secretion requires RAB11 recycling endosomes **a**, Representative model depicting the essential role of RAB11 and KIFA13A in the recycling endosomal pathway. **b**, Representative fluorescence images visualizing HA-tagged RAB11A and mitochondria (stained for TOMM20) in cells treated as indicated for 15 hours. A larger merged version of the section indicated by rectangles are shown on the right. Scale bar, 10 µm. **c**, Representative image of enlarged RAB11-positive recycling endosomes containing multiple mitochondria including the size of the endosome indicated. **d**, Plot profiles generated by scanning along the arrow indicated to display intensity values and distances in microns across the observed RAB11 vesicle. **e**, Scatter plot showing mitochondrial proteins of secretome proteomics analyses in HeLa/PRKN cells with or without RAB11A knockout (KO) following GTPP treatment (n=2 biological replicates). **f**, Bar plots showing means of mitophagy-positive cells (n=3 biological replicates). **g**, Scatter plot showing mitochondrial proteins of secretome proteomics analyses in HeLa/PRKN cells with or without KIF13A knockout following GTPP treatment (n= 2 biological replicates). **h**, Bar plots showing means of mitophagy-positive cells (n=3 biological replicates). All P-values were calculated using a one-way ANOVA with Tukey’s multiple comparisons test. All error bars represent mean ± s.d.

**Fig. 4:**
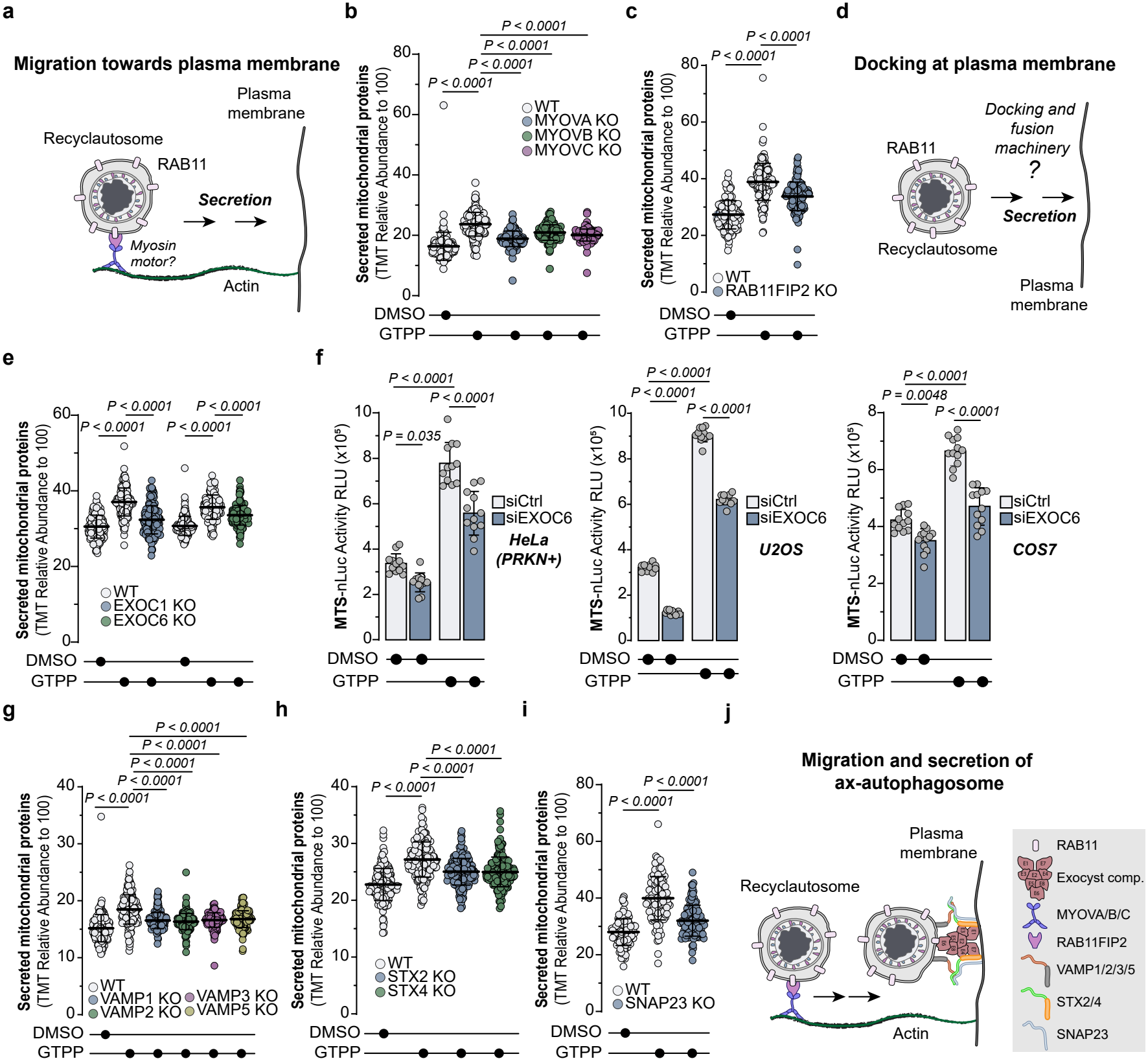
The exocyst complex and SNAREs mediate ax-autophagosome secretion. **a**, Schematic model illustrating the migration of recyclautosomes towards the plasma membrane prior to their secretion. **b**, **c**, Scatter plots displaying mitochondrial proteins from the secretome proteomics analysis of HeLa/PRKN cells harboring a myosin-V A, B or C (MYOVA/B/C) knockout (KO), or RAB11FIP2 KO (n=2 biologically replicates). **d,** Schematic model illustrating the docking of recyclautosomes at the plasma membrane prior to secretion. **e**, Scatter plot showing mitochondrial proteins of secretome proteomics analyses of HeLa/PRKN cells with EXOC1/6 KOs compared to HeLa/PRKN cells (n=2 biologically replicates). **f**, Bar plots showing MTS-nanoluciferase intensities across various cell lines upon a control or EXOC6 knockdown (n=12 biological replicates). **g - i**, Scatter plots showing mitochondrial proteins of secretome proteomics analyses in HeLa/PRKN cells with VAMP1/2/3/5, STX2/4, or SNAP23 KOs compared to HeLa/PRKN cells (n=2 biologically replicates). **j**, Working model illustrating the migration and secretion of ax-autophagosomes through recycling endosomes. All P-values were calculated using a one-way ANOVA with Tukey’s multiple comparisons test. All error bars represent mean ± s.d.

**Fig. 5:**
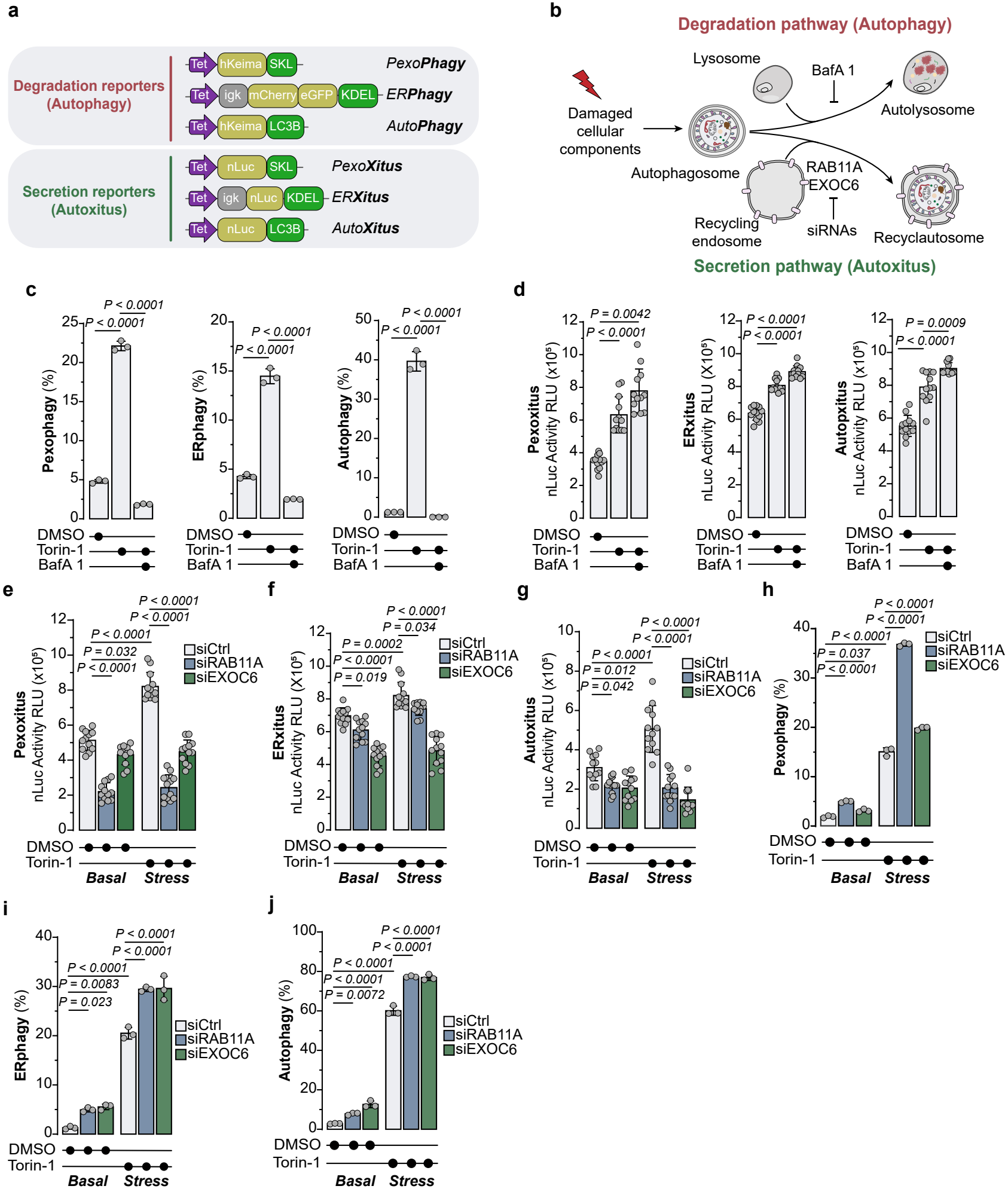
Damaged organelles are secreted by the recycling endosomal pathway **a**, Schematic diagram illustrating autophagy and autoxitus reporters for several organelles. **b**, Schematic diagram illustrating the secretory versus degradation pathways and the perturbations used for their inhibition. **c,** Bar plots displaying percentage of autophagy-positive cells (n=3 biological replicates). **d**, Bar plots nanoluciferase intensity from conditioned media of HeLa cells expressing autoxitus reporters for different organelles (n=12 biological replicates). **e-g**, Bar plots presenting nanoluciferase intensity from conditioned media of HeLa cells expressing autoxitus reporters for different organelles treated with Torin-1 following different knockdowns (n=12 biologically replicates). **h-j**, Bar plots showing autophagy-positive cells following knockdowns for different organelles (n=3 biological replicates). All P-values were calculated using one-way ANOVA with Tukey’s multiple comparisons test, unless otherwise indicated. All error bars represent mean ± s.d.

## Discussion

Our study reveals critical molecular and mechanistic insights into the regulation of selective and bulk “autoxitus,” a process in which autophagosomes are secreted via recycling endosomes. We demonstrate that, upon the induction of mitophagy, mitochondria-enriched autophagosomes are secreted from cells (referred to as “mitoxitus”), revealing an alternative pathway to the conventional mitophagy degradation route. Furthermore, we observed that the mitoxitus pathway is amplified when there is impaired fusion between autophagosomes and lysosomes. This suggests that mitoxitus not only plays a role in cellular quality control by alleviating cellular stress but also acts as a compensatory mechanism under conditions of lysosomal or autophagosomal fusion dysfunction.

Autoxitus extends beyond damaged mitochondria; our findings also reveal that it involves other compromised organelles, including peroxisomes (pexoxitus) and the endoplasmic reticulum (ERxitus), in addition to bulk autophagy. While prior studies have highlighted the involvement of multivesicular bodies (MVBs) in autophagic cargo secretion^9,10,13,55^, our findings reveal an additional and distinct pathway for both selective and bulk autoxitus that is mediated through the RAB11A-mediated slow recycling endosomal pathway. This pathway relies on specific trafficking motors (KIF13A, MYO5V) and plasma membrane docking machinery, including the exocyst complex, VAMPs, syntaxins, and SNAP23. We propose that autoxitus is distinct from secretory autophagy pathway, yet works alongside autophagy to act as a quality control mechanism, alleviating cellular stress by secreting autoxitus-autophagosomes that carry damaged components

Previous studies have highlighted the transfer of organelles between cells in both healthy and diseased states^57^, demonstrating a role in stimulating immune responses, facilitating the clearance of damaged mitochondria, suppressing pro-inflammatory cytokine production, and other cellular effects^58^. Autoxitus offers an intriguing pathway to evaluate in future studies to determine its possible contribution to these effects as a selective and efficient pathway for the secretion of organelles and other cargo.

## Methods

### Cell culture and treatments

HeLa, COS-7, U2OS and HEK293T cell lines were purchased from ATCC. HeLa cells were maintained in RPMI 1640 medium supplemented with 10 % non-dialyzed FBS, whereas COS-7, U2OS, and HEK293T cells were cultured in DMEM with 10 % non-dialyzed FBS. For secretome profiling experiments, cells were treated with the indicated inhibitors in FBS-free media. All cells were cultured at 37 °C and 5% CO2 in a humidified incubator and were routinely tested for mycoplasma contamination using the MycoAlert Mycoplasma Detection Kit. Knockdown experiments were conducted using Lipofectamine RNAiMAX following the manufacturer’s protocol. The siRNAs used were ON-TARGETplus siRNAs from Dharmacon targeting RAB11A (J-004726-07) and EXOC6 (J-021404-05). Mitochondrial stress was induced by treating cells with 10 µM GTPP, 2.5 µM CDDO, and 10 µM CCCP for 15 h. Endoplasmic reticulum stress was induced with 1 µM Thapsigargin for 15 h, while general cellular stress was induced using 1 µM Torin for 24 h.

### Lentiviral packaging, infection and selection

CRISPR-mediated gene editing was applied to generate knockout cells lacking specific target genes (Supplementary Table 26). Briefly, the guides were cloned via BSMBI restriction into lentiCRISPRv2 (Addgene #52961) and then transfected with lentiviral vectors using Lipofectamine 2000 into HEK293T cells with media containing 1/10 of culture volume OptiMEM I for 24 h. Virus-containing Conditioned media was collected 2 days after transfection and clarified using a 0.45 µM filter. Knockout cell lines and HeLa overexpress PRKN cell line were transduced with 1 ml of virus containing CM containing 8 µg/ml polybrene and incubated for 2 days. Cells were selected 24 h post-transduction with appropriate antibiotics for 10 days. The modified cell lines continued cultured under their selection media. For the generation of tetracycline-inducible stable cell lines, the following constructs were cloned in pLenti viral vector: MTS-nLuc, HA (control), HA-RAB11A, nLuc-LC3B, nLuc-SKL, igk-nLuc-KDEL, and igk-mCherry-GFP-KDEL. For constitutive expression stable cell lines, the cloned constructs included CMV-MTS-keima-IRES-PRKN2, CMV-keima-LC3B, and CMV-keima-SKL. All cloned constructs were verified by SANGER sequencing. Following verification, generation of stable cell line were established using lentiviral packaging as stated above.

### Annexin V and PI assay

Apoptosis was assessed using flow cytometry with the Fluorescein Isothiocyanate (FITC) Annexin V/Dead Cell Apoptosis Kit (Invitrogen), following the manufacturer’s instructions. In brief, cells were plated and treated as indicated. Both conditioned media and cells were collected, washed once with 1x annexin binding buffer, and ¼ of the samples were resuspended in 1x annexin binding buffer. The samples were labeled with Alexa Fluor® 488 Annexin V and a 100 µg/ml PI working solution. After a 15 min incubation at room temperature, the samples were diluted in 1x annexin binding buffer and analyzed via flow cytometry, measuring fluorescence emissions at 530 nm (e.g., FL1) and >575 nm (e.g., FL3).

### Autophagy and selective autophagy assays flux

Flow cytometry was performed using either a BD LSRFortessa or a BD FACSymphony A5. Briefly, events were gated to select viable, single-cell populations exhibiting KEIMA fluorescence. Dual excitation was carried out at 405 nm (pH 7) and 561 nm (pH 4), with 582/15 nm emission filters for the BD LSRFortessa or 610/20 nm filters for the BD FACSymphony A5, and 610/20 nm filters for 561 nm excitation in both cases. The percentage of lysosomal mt-mKEIMA was determined by analyzing the 561 nm/488 nm fluorescence ratio. For measuring ER-phagy flux, initial attempts to use the KEIMA system with the ER did not yield significant changes as observed in other organelles. Consequently, the mCherry-GFP system was employed, where the mCherry (PE) to GFP (FITC) fluorescence ratio was analyzed, and the percentage of cells undergoing ER-phagy was calculated. Data were processed using FlowJo software (v10, Tree Star).

### Mitochondrial DNA identification

EVs were isolated from untreated and GTPP treated cells. The EVs were then split into three equal aliquots. One sample was left untreated, another sample treated with 1 U DNAse I at 37°C for 1 h, and the last was mixed with TX-100 to a final concentration of 1 % prior to DNAse I treatment. The enzyme was deactivated at 70 °C 10 min. DNA was purified using DNA extraction kit invitrogen according to their protocol from treated cells. To identify mt-DNA, Rolling Circle PCR was conducted using Q5 high-fidelity DNA polymerase. Each amplification was performed on purified DNA with primers designed to target the mt-genome (Supplementary Table 27) as following; (i) Polymerase activation (2 min at 95 °C), (ii) amplification stage (20 cycles, with each cycle consisting of 10 seconds at 95 °C, 30 seconds at 72 °C, and 4 min at 72 °C), and (iii) extension stage (2 min at 72 °C). Amplified PCR products were then separated and visualized on 0.8% agarose gel.

### Extracellular vesicles isolation and purification

Cells were seeded overnight in 10-cm culture dishes to be at approximately 80% confluence on the day of treatment. Cells were treated with 10 µM GTPP with RPMI media containing FBS for 15 h. Conditioned media was collected and centrifuged serially at 1,000 g for 10 min to pellet cells, 3,000 g for 30 min to pellet cellular debris and apoptotic bodies, and then 40,000 rpm for 70 min at 4 °C to pellet EVs. The EV pellets were gently resuspended in PBS and subjected to ultracentrifugation for an additional 70 min at 40,000 rpm to prepare EV samples for subsequent processing as detailed below. For EVs purification, Iodixanol density gradient was performed. The EVs were gently resuspended in 0.5 ml PBS and carefully layered onto a continuous 10-60% iodixanol gradient formed manually gently by pipetting 1.5 ml of each 60%, 30%, 10% layer on top of each other and then ultracentrifuged at 40,000 rpm for 18 h at 4 °C. Subsequently, 0.5 ml fractions from the gradient were top unloaded, and diluted in 4.5 ml of PBS. The diluted fractions were spun at 40,000 rpm for 70 min at 4 °C and the pellets were resuspended in 1x SDS buffer for analysis by immunoblotting.

### Protease protection assay

For protease protection assays, Pelleted EVs were split into three equal aliquots. One sample was left untreated, another sample treated with 5 ug/ml proteinase K on ice for 20 min, and the last was mixed with TX-100 to a final concentration of 1% prior to proteinase K treatment.

Proteinase K was inactivated with 5 mM phenylmethane sulfonyl fluoride (PMSF) (5 min on ice) and samples were then mixed with Laemmli buffer for immunoblot analysis.

### Electron microscopy sample preparation

HeLa cells cultivated on gas cover slips were fixed in 2.5% glutaraldehyde with 2% sucrose and 50mM KCl, 2.6mM MgCl2, 2.6mM CaCl2 in 0.1M Cacodylate buffer for 30min room temperature and overnight at 4°C. The samples were rinsed in buffer 3 times followed by fixation in 1% osmiumtetroxide in 0.1M cacodylate buffer for 1h at 4°C. After rinising 3 times in water the samples were stained in 0.5% uranylaceltate in water over night at 4°C. After rinsing in water the samples were dehydrated in a graded ethanol series (from 40% to 100%) at RT. The cover glass was then placed on beam capsules filled with Spurr’s (Serva, Heidelberg, Germany) and polymerized at 60°C.

Sections of 70 nm were obtained by sectioning with an ultramicrotome Leica EM UC7 (Leica Microsystems, Vienna, Austria) and mounted on a slot grid. Sections were counterstained using uranyl acetate in water for 5 min and lead citrate (Reynold’s) for 3 min and imaged in a transmission electron microscope JEOL JEM-1400 (JEOL, Tokyo, Japan) operating at 80kV and equipped with a 4K TemCam F416 (Tietz Video and Image Processing Systems GmBH, Gautig, Germany).

### Immunoblotting

For whole cell lysates, the cells were washed three times with PBS and then lysed directly on the plate using RIPA buffer supplemented with a protease inhibitor cocktail and benzonase. The mixture was incubated on ice for 30 min, followed by centrifugation at 12,000 rpm for 20 min at 4 °C to remove cellular debris. Protein concentration was quantified using BCA assay and equal amount of proteins in all conditions were mixed with Laemmli buffer. Samples were resolved by SDS–polyacrylamide gel electrophoresis (PAGE) and transferred to polyvinylidene fluoride membrane. Membrane was blocked for 45 min with LICOR blocking solution, then incubated for 1 h at room temperature with primary antibody in 1% BSA in PBS solution. Washing was done 3 times with PBS with 0.01% Tween-20 and later, incubated for 1 h at room temperature with secondary antibody (1: 10,000). Immunoblots were washed, visualized, and processed with Image Studio Lite V5.2. Antibodies (1:1,000) to the following proteins were used for the immunodetection of proteins using horseradish peroxidase-conjugated anti-mouse (Cytiva, NA931) and anti-rabbit (Cytiva, NA934) secondary antibodies (1: 10,000): anti-TOM20 (Proteintech, catalogue no. 11802-1-AP, 1:1,000), anti-HSP60 (Proteintech, catalogue no. 15282-1-AP, 1:1,000), anti-TOMM40 (Proteintech, catalogue no. 18409-1-AP, 1:1,000), anti-LONP1 (Proteintech, catalogue no. 15440-1-AP, 1:1,000), anti-ACTB (SantaCruz, catalogue no. sc69879, 1:4,000), anti-NanoLuc (Promega, catalogue no. N7000, 1:1,000), anti-CD9 (Proteintech, catalogue no. 20597-1-AP, 1:1,000), anti-p62 (SQSTM1) (MBL science, catalogue no. PM045, 1:1,000), anti-LC3B (Invitrogen, catalogue no. PA1-16930, 1:1,000), and anti-Vinculin (Proteintech, catalogue no. 66305-1-Ig, 1:1000).

### Mitochondrial isolation

Cells were harvested using trypsin/EDTA treatment and washed with PBS. The cells were then resuspended in ice-cold MTE buffer (pH 7.4) containing 270 mM D-mannitol, 10 mM TRIS, and 0.1 mM EDTA, supplemented with 1× complete EDTA-free protease inhibitor cocktail (Roche, 11836170001). Lysis was performed by sonication (25% maximum amplitude, 3 pulses of 10 s each with 10 s pauses, using a Sonic Vibra Cell). Cell debris was removed by centrifugation at 1400 g for 10 min at 4 °C, and the supernatant was further centrifuged at 15,000 g for 10 min at 4 °C to isolate crude mitochondria. The resulting pellet was washed once with MTE buffer and used for immunoblotting.

### Immunofluorescence and fluorescence microscopy

Cells were seeded overnight in a coverslip in a 12 well plate till reaching 70% confluence, then treated with the indicated inhibitors for 15 h. Treated cells were washed with cold PBS and directly fixed with cold 4% paraformaldehyde (PFA) in PBS pH 7.4 for 15 min at room temperature. For plasma membrane staining, CellBrite Fix Membrane Stain was used according to the manual. The fixed samples were then washed three times with PBS permeabilized for 20 min at 4 °C with cold 0.1% saponin and 5% FBS in PBS pH 7.4. Samples were incubated with primary antibody (1: 250 - 500): TOM20, CD71, PEX14, LC3B, FAM134B, and HA for 1 h at room temperature, then followed by three times washes with 0.1% saponin, and later incubated with the appropriate secondary antibodies (1: 10,000) for 1 h at room temperature. Immunostained samples were washed three times and mounted with or without DAPI. Slides were imaged using a Leica SP8 confocal microscope fitted with a ×63 oil-immersion lens and analysed with ImageJ software (version 1.51w).

### Nano luciferase assay

Targeted nano luciferase-expressing cell lines were seeded in a 96-well plate and treated with 100 µl of 10% FBS-containing media supplemented with or without the specified inhibitors. For detecting secreted nano luciferase, the conditioned media was collected and spun at 1000 g for 10 min at 4 °C to remove cell debris. 25 µl of conditioned media (CM) was transferred into white opaque 96 well plate. 75 µl of water were added to final volume 100 µl, then 100 µl Nano luciferase assay buffer containing Nano luciferase substrate was added on the diluted CM. The samples were mixed briefly and the luminescence intensity were measured by synergy h1 microplate reader (biotek). To measure nano luciferase in cells, the cells were washed with 1x PBS and lysed directly in a white opaque 96-well plate. A 1% aliquot of the lysate was used to measure nano luciferase intensity.

### Quantitative polymerase chain reaction analysis

Total RNA was extracted from cells using the NucleoSpin RNA Plus kit (Macherey-Nagel) in accordance with the manufacturer’s protocol. cDNA synthesis was carried out using the High-Capacity cDNA Reverse Transcription Kit (Applied Biosystems). Quantitative polymerase chain reaction (qPCR) was conducted using the primaQuant SYBRGreen Master Mix without ROX (Steinbrenner Laborsysteme), following the manufacturer’s instructions. KiCqStart SYBR Green primers from Sigma (Supplementary Table 28) were employed for qPCR analysis. The measurements were performed on the LightCycler 480 real-time PCR system (Roche) using the LightCycler 480 SW (v1.5) software in a 384-well format. ACTB served as the internal control, and transcript fold changes were determined using the comparative Ct (ΔΔCt) method.

### Sample preparation for LC-MS/MS

For whole cell proteome, Cell pellets were lysed with lysis buffer (2% SDS, 50 mM Tris-HCl pH 8.5, 10 mM TCEP, 40 mM chloroacetamide and protease inhibitor cocktail tablet [EDTA-free, Roche]). Samples were incubated for 5 min at 95 °C before sonication with Sonic Vibra Cell at 1 s ON/ 1 s OFF pulse for 30 s at a maximal amplitude of 45% to shear genomic DNA. After sonication, samples were incubated for 10 min at 95 °C. For secretome profiling, conditioned media without serum was collected and centrifuged serially at 1,000 g for 10 min to pellet cells, 3,000 g for 20 min to pellet cellular debris and apoptotic bodies. Clear conditioned media was snap frozen in liquid nitrogen, then lyophilized overnight. Afterwards, the CM was resuspended in lysis buffer and then processed as whole cell proteome samples.

Proteins were precipitated using 3 volumes of ice-cold methanol, 1 volume Chloroform and 2.5 volumes ddH2O. After centrifugation at 4,000 g for 45 min at 4 °C, the upper aqueous phase was aspirated and 3 volumes of ice-cold methanol were added. Samples were mixed and proteins pelleted by centrifugation at 4,000 g for 15 min at 4 °C. Supernatant was discarded and pellets washed one additional time with ice-cold methanol. Protein pellets were dried at RT for further use. Proteins were resuspended in 8 M Urea, 10 mM EPPS pH 8.2 and protein concentration determined using a BCA assay (ThermoFisher Scientific, 23225). Samples were then diluted to 4 M urea using digestion buffer (10 mM EPPS pH 8.2) and incubated with LysC (Wako Chemicals) at 1: 50 (w/w) ratio for 4 h at 37 °C and were further diluted to 1 M Urea using digestion buffer with 1 mM CaCl2 final concentration and incubated at a 1: 100 (w/w) ratio of Trypsin (Promega, V5113) overnight at 37 °C. Digests were acidified using trifluoroacetic acid (TFA) to a pH of 2-3 and peptides purified using using Empore C18 (Octadecyl) resin material (3M Empore). Material was activated with Methanol, followed by one wash each with 70% acetonitrile / 0.1% TFA and 0.1% TFA. Samples were resuspended in 0.1% TFA and loaded to resin material. Peptides were washed with 0.1% TFA and eluted with 70% acetonitrile (ACN). Eluates were dried and stored for further processing.

Peptides were resuspended in TMT labelling buffer (0.2 M EPPS pH 8.2, 10% Acetonitrile) and peptide concentration determined by µBCA (ThermoFisher Scientific, 23235). Peptides were mixed with TMT reagents (ThermoFisher Scientific, 90111, A37724, 90061) in 1: 2 (w/w) ratio (2 µg TMT reagent per 1 µg peptide). Reactions were incubated for one hour at RT and subsequently quenched by addition of hydroxylamine to a final concentration of 0.5% at RT for 15 min. Samples were pooled in equimolar ratio (unless stated otherwise), acidified, and dried for further processing. Before MS-analysis, peptide samples were purified using Empore C18 (Octadecyl) resin material (3M Empore) as described before, except peptides were resuspended in 3% Acetonitrile / 0.1%TFA and washed with 3% Acetonitrile / 0.1% TFA. After elution, samples were dried and resuspended in 2% Acetonitrile / 1% formic acid (FA) for LC-MS^2/3^. For peptide fractionation, Peptide fractionation was performed using the Pierce high-pH reversed-phase fractionation kit (Thermo) following the manufacturer’s instructions. The peptides were divided into eight fractions, dried using a vacuum concentrator, and resuspended in 2% acetonitrile / 1% formic acid for LC-MS analysis.

### Mass spectrometry

All mass spectrometry data was acquired in centroid mode on an Orbitrap Fusion Lumos mass spectrometer hyphenated to an easy-nLC 1200 nano HPLC system using a nanoFlex ion source (ThermoFisher Scientific) applying a spray voltage of 2.6 kV with the transfer tube heated to 300 °C and a funnel RF of 30%. Internal mass calibration was enabled (lock mass 445.12003 m/z). Peptides were separated on a self-made 32 cm long, 75 µm ID fused-silica column, packed in house with 1.9 µm C18 particles (ReproSil-Pur, Dr. Maisch) and heated to 50 °C using an integrated column oven (Sonation). HPLC solvents consisted of 0.1% Formic acid in water (Buffer A) and 0.1% Formic acid, 80% acetonitrile in water (Buffer B).

For total proteome analysis, a synchronous precursor selection (SPS) multi-notch MS3 method was used in order to minimize ratio compression as previously described ^59^. Individual peptide fractions were eluted by a non-linear gradient from 4 to 60% B over 217 minutes followed by a step-wise increase to 95% B in 7 min which was held for another 8 min. Full scan MS spectra (350-1400 m/z) were acquired with a resolution of 120,000 at m/z 200, maximum injection time of 50 ms and AGC target value of 4 x 10^5^. The 20 most intense precursors with a charge state between 2 and 6 per full scan were selected for fragmentation (“Top 20”) and isolated with a quadrupole isolation window of 0.4 Th. MS2 scans were performed in the Ion trap (Turbo) using a maximum injection time of 120 ms, AGC target value of 2 x 10^4^ and fragmented using CID with a normalized collision energy (NCE) of 35%. SPS-MS3 scans for quantification were performed on the 10 most intense MS2 fragment ions with an isolation window of 0.7 Th (MS) and 2 m/z (MS2). Ions were fragmented using HCD with an NCE of 60% and analysed in the Orbitrap with a resolution of 50,000 at m/z 200, scan range of 100-1000 m/z, AGC target value of 1.5 x10^5^ and a maximum injection time of 150 ms. Repeated sequencing of already acquired precursors was limited by setting a dynamic exclusion of 60 seconds and 7 ppm and advanced peak determination was deactivated.

### Processing of raw files

Raw files were analyzed using Proteome Discoverer (PD) 2.2 and 2.4 software (ThermoFisher Scientific). Files were recalibrated using the *Homo sapiens* SwissProt database (TaxID:9606, version 2017-06-07) with methionine oxidation (+15.995) as dynamic modification and TMT6 (+229.163) for TMT 11 plex and TMTpro (+304.207) for TMT 16 plex at the N terminus and carbamidomethyl (+57.021) at cysteine residues were set as fixed modifications. Spectra were selected using default settings and database searches performed using SequestHT node in PD. Database searches were performed against trypsin digested *Homo sapiens* SwissProt database and a FASTA file of common contaminants (`contaminants.fasta` provided with MaxQuant) for quality control. Static modifications were set as TMT6 or TMTpro at the N terminus, (K) and carbamidomethyl at cysteine residues. As dynamic modification methionine oxidation was set. After search, posterior error probabilities were calculated and PSMs filtered using Percolator using default settings. Consensus Workflow for reporter ion quantification was performed with default settings, except the minimal signal-to-noise ratio was set to 10. Results were then exported to Excel files for further processing.

### Statistics and plots

A general statistical analysis was performed with a two-tailed Student’s t test (considered significant for P ≤ 0.05), unless it was stated otherwise. All plots were created using the R packages ggplot2 (v.3.3.3), gplots (v.3.1.1) and GraphPad prism (v.8). Visualization of the final figures was done with Adobe Illustrator CS5.

## Code availability

No custom code was used in this study.

## Acknowledgements

We acknowledge the Electron Microscopy Core Facility (EMCF) at Heidelberg University for assistance with electron microscopic analysis. The EMCF is a DFG-registered research infrastructure (RI 00565). We thank the Center for Functional Proteomics (Goethe University Frankfurt) for support with mass spectrometry measurements. Part of the work was carried out at the Institute of Biochemistry II (Goethe University Frankfurt). This work was supported by funding to C.M. from the European Research Council under the European Union’s Horizon 2020 Research and Innovation Programme (Grant ERC StG 803565 and grant ERC CoG 101125845 to C.M.), the Deutsche Forschungsgemeinschaft (German Research Foundation; Projects, 259130777 (SFB1177 Selective Autophagy), 456687919 (SFB1531 Stroma-vascular damage control) and 403765277 (mass spectrometer), the Hessian Ministry for Arts and Sciences Top Professorship and Clusterproject EnABLE, the VolkswagenStiftung, the Alfons und Gertrud Kassel-Stiftung, the Dr. Rolf M. Schwiete-Stiftung and the Johanna Quandt-Universitäts-Stiftung.

## Author information

### Authors and Affiliations

Institute of Molecular Systems Medicine, Faculty of Medicine, Goethe University Frankfurt, Frankfurt am Main, Germany Shady Amr & Christian Münch

## Contributions

S.A. performed the experiments and data analysis. S.A. and C.M. interpreted the data and conceptualized the project. C.M. conceived and supervised this project and obtained funding. S.A. and C.M. wrote the paper.

---

**Extended Data Fig. 1:**
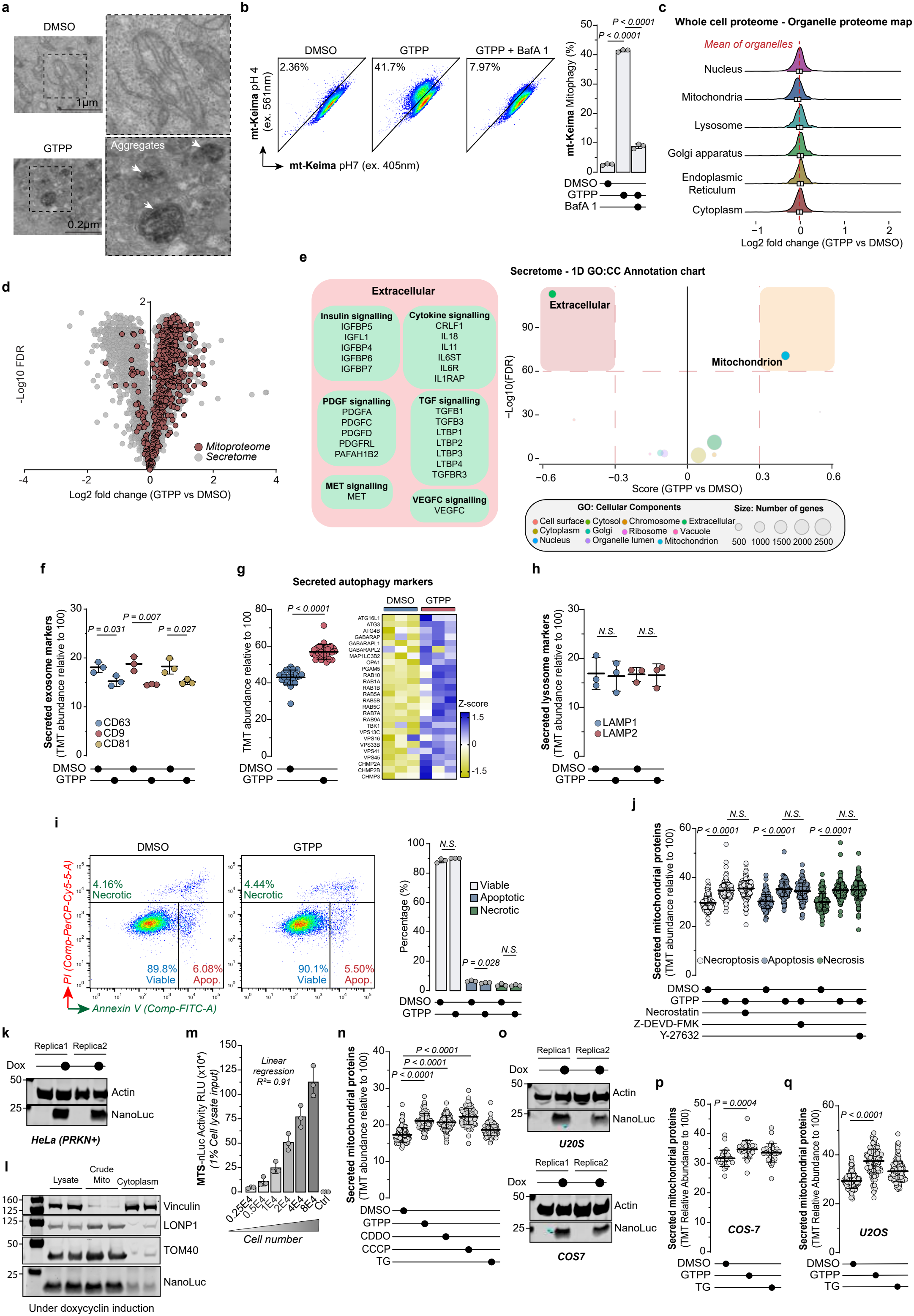
Mitochondria secretion is conserved across cell lines and is independent of cell death. **a**, Electron microscopy images showing control or GTPP-treated cells. Scale bars and protein aggregates are indicated. **b**, Representative plots of mitophagy flux FACS analyses (left) and bar plots displaying the percentage of mitophagy-positive cells (right, n=3 biological replicates). **c**, Organelles proteome map analyses of quantitative whole-cell proteomics data. **d**, Volcano plot of the secretome proteomics highlighting the enrichment of mitochondrial proteome. **e**, One-dimensional GO annotation chart illustrating cellular component enrichments in the secretome proteomics. **f**, Scatter plots depicting exosomal markers in the secretome proteomics. P-values were calculated using a two-tailed unpaired Student’s t-test. **g**, Scatter plot (left) accompanied by heat map (right) showing the enrichment of autophagy proteins in the secretome proteomics. **h**, Scatter plots depicting lysosomal marker proteins LAMP1 and LAMP2 in the secretome proteomics. P-values were calculated using a two-tailed unpaired Student’s t-test. **i**, FACS analysis of Annexin V/PI staining for measuring cell viability (left). Bar plots showing the percentage of cells in the indicated gates (right). P-values were calculated using a two-tailed unpaired Student’s t-test (n=3 biological replicates). **j,** Scatter plot showing secretome proteomics analyses of the mitochondrial proteome (n=3 biological replicates). **k, l**, Immunoblot images showing MTS-nanoluciferase expression and its expression in mitochondrial fractions. **m**, Correlation plot for MTS-nanoluciferase luminescence intensity plotted against cell number (n=3 biological replicates). **n**, Scatter plot showing secretome proteomics analyses of the mitochondrial proteome under mitochondrial stresses from mitochondrial HSP90 inhibitor GTPP, mitochondrial LONP1 inhibitor CDDO, mitochondrial membrane potential uncoupler CCCP versus ER stress inducer thapsigargin (TG) (n=3 biologically replicates). **o**, Immunoblot images showing MTS-nanoluciferase expression in different cell lines. **p, q,** Scatter plots showing secretome proteomics analyses of the mitochondrial proteome of human U2OS and monkey COS-7 cells following the indicated treatments (n=3 biologically replicates). All P-values were calculated using one-way ANOVA with Tukey’s multiple comparisons test, unless otherwise indicated. All error bars represent mean ± s.d.

**Extended Data Fig. 2:**
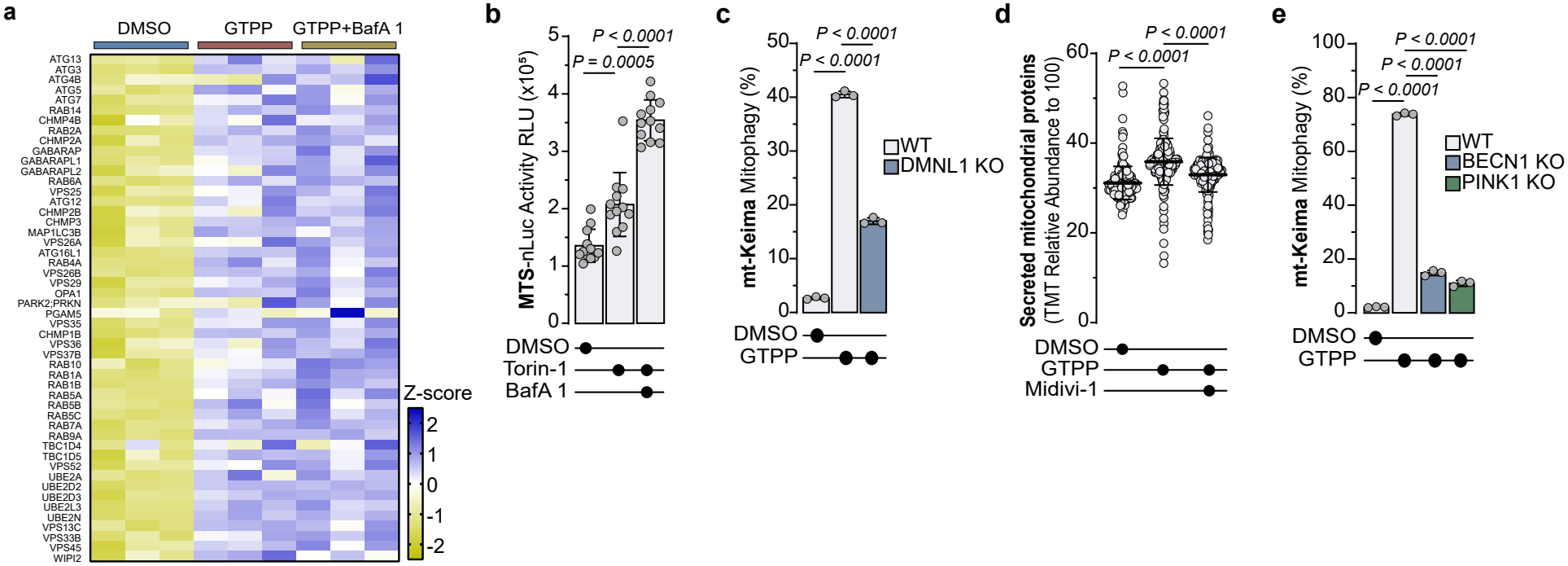
Secretion of mitochondria requires mitophagy pathway components. **a**, Heat map showing the secreted autophagy markers in the secretion proteomics data. **b**, Bar plot displaying the quantification of MTS-nanoluciferase intensity showing the mean comparison of secreted MTS-nanoluciferase from HeLa/PRKN cells following treatment indicated (n=12 biological replicates). **c**, Bar plots showing the mean percentage of mitophagy-positive HeLa/PRKN with DRP1 knockout cells compared to HeLa/PRKN cells following GTPP treatment. **d**, Scatter plot showing secretome proteomics analyses of the mitochondrial proteome in HeLa/PRKN cells treated with GTPP and GTPP co-treated with Midiv-1, compared to DMSO (n=2 biologically replicates). **e**, Bar plots showing the mean percentage of positively gated mitophagy in BECN1 and PINK1 knockout cells compared to HeLa/PRKN cells following GTPP treatments. All P-values were calculated using a one-way ANOVA with Tukey’s multiple comparisons test. All error bars represent mean ± s.d.

**Extended Data Fig. 3:**
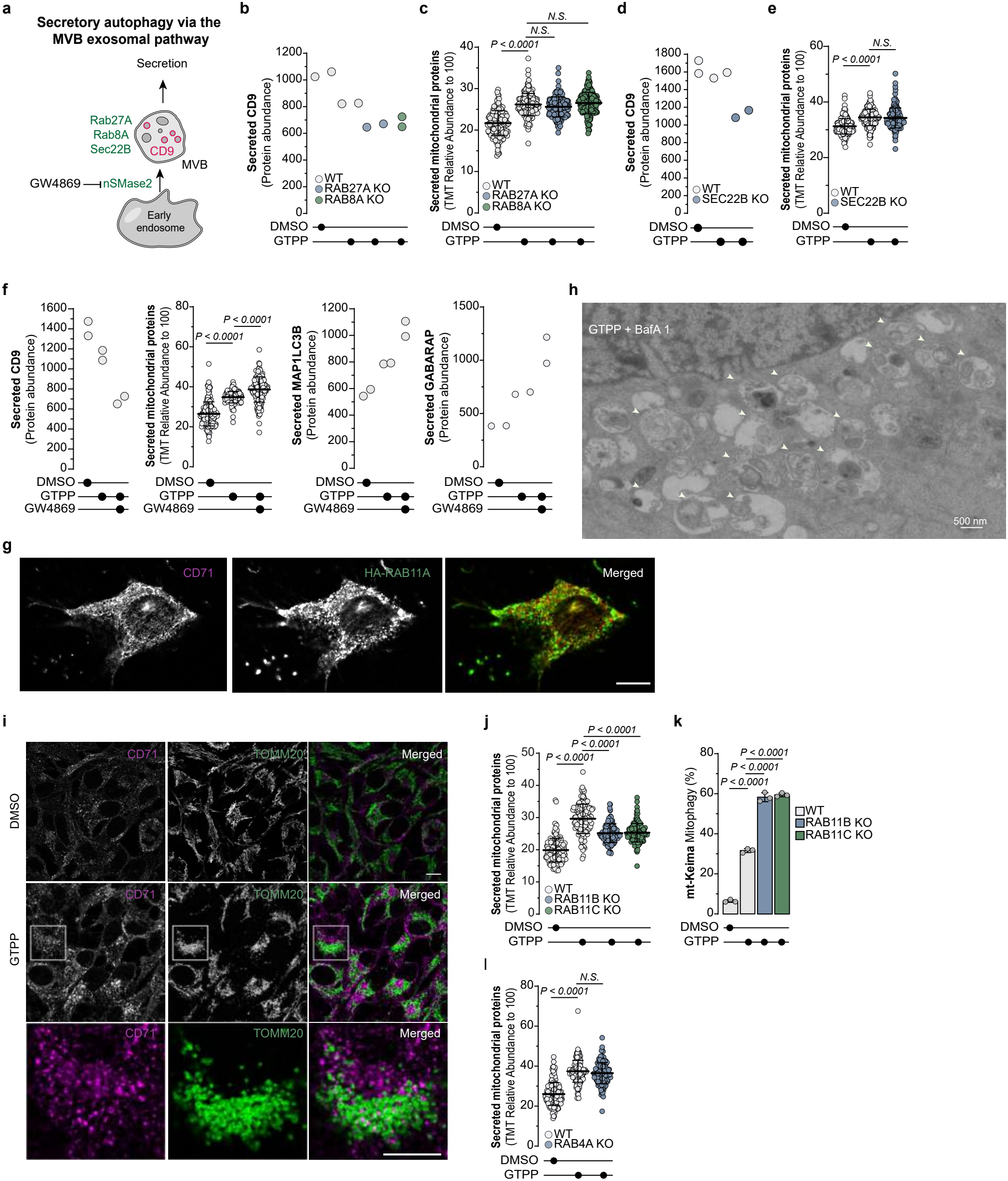
Recycling endosomes mediate autophagosome secretion. **a**, Representative model depicting the MVB exosomal pathway and the disruptions introduced to the pathway. **b, c**, Secretome proteomics analyses of HeLa/PRKN cells with RAB27A or RAB8A knockout compared to HeLa/PRKN cells (n= 2 biological replicates). Scatter plots showing CD9 (b) or mitochondrial proteome (c) abundance changes in the secretome. **d, e**, Secretome proteomics analyses of HeLa/PRKN cells with SEC22B knockout compared to HeLa/PRKN cells (n= 2 biological replicates). Scatter plots showing CD9 (d) and mitochondrial proteome (e) abundances in the secretome. **f**, Secretome proteomics analyses of HeLa/PRKN treated with GTPP or GTPP and GW4869 compared to DMSO (n= 2 biological replicates). Scatter plots showing CD9, mitochondrial proteome, GABARAP and MAPLC3B abundances in the secretome. **g**, Representative fluorescence micrographs showing co-immunostaining of HA-RAB11A (green) and CD71, a marker for recycling endosomes. Scale bar, 10 µm. **h**, Representative transmission electron micrographs of HeLa/PRKN co-treated with GTPP and BafA. Scale bar as indicated. **i**, Representative fluorescence micrographs representing co-immunostaining for TOM20 (green) and CD71. Scale bar, 10 µm. **j**, Scatter plot showing secretome proteomics analyses of the mitochondrial proteome of HeLa/PRKN cells with RAB11B or RAB11C knockouts compared to HeLa/PRKN cells upon GTPP treatment (n= 2 biological replicates). **k**, Bar plots showing mean percentages of mitophagy-positive cells (n=3 biological replicates). **l**, Scatter plot showing secretome proteomics analyses of the mitochondrial proteome of HeLa/PRKN cells with or without RAB4A knockout (n= 2 biological replicates). All P-values were calculated using a one-way ANOVA with Tukey’s multiple comparisons test. All error bars represent mean ± s.d.

**Extended Data Fig. 4:**
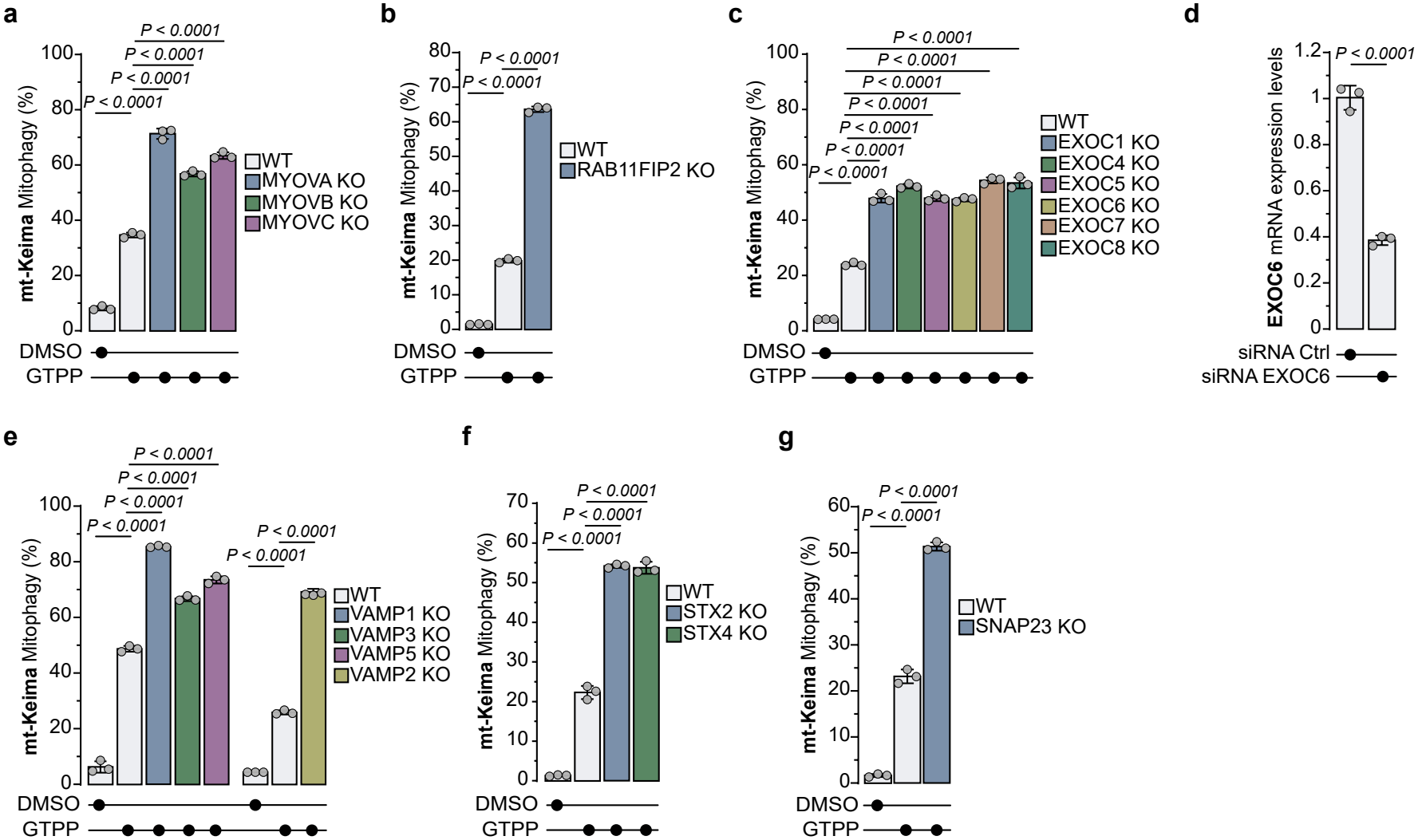
**Recyclautosome traffics to the plasma membrane via the recycling endosomal pathway a-c**, Bar plots showing the mean percentages of mitophagy-positive HeLa/PRKN+ cells with the indicated knockouts, after control or GTPP treatment for 15 hours (n=3 biological replicates). **d**, Bar plots showing the relative transcript levels of EXOC6 genes measured by qPCR. P-values were calculated using a two-tailed unpaired Student’s t-test (n=3 biological replicates). **e-g**, Bar plots showing the mean percentage of mitophagy-positive HeLa/PRKN+ cells upon indicated knockouts, after control or GTPP treatment for 15 hours (n=3 biological replicates). All P-values were calculated using a one-way ANOVA with Tukey’s multiple comparisons test, unless otherwise indicated. All error bars represent mean ± s.d.

**Extended Data Fig. 5:**
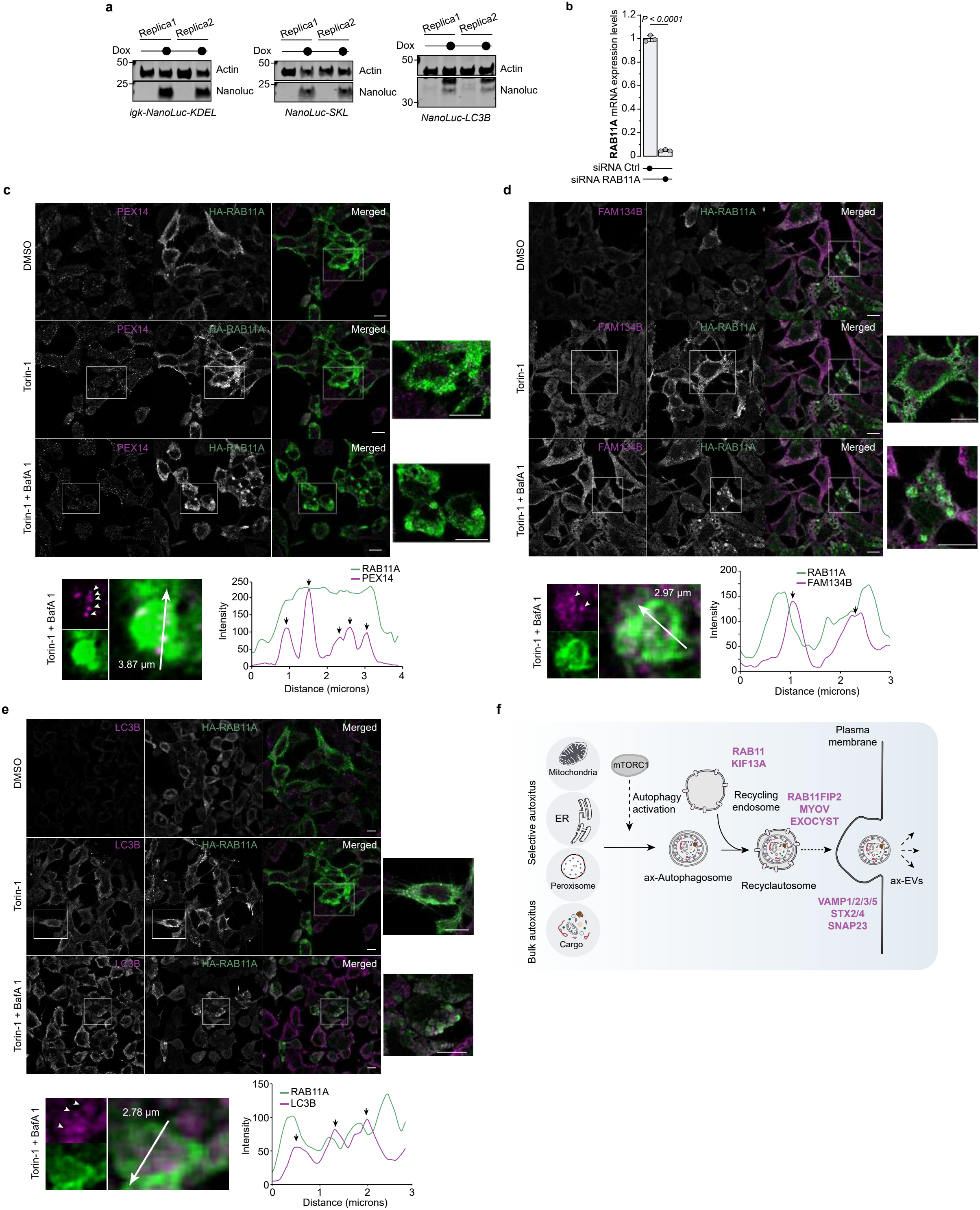
Recycling endosomes secrete damaged organelles. **a**, Western blot images showing the expression of nanoluciferase-tagged organelles (n= 2 biological replicates). **b**, Bar graphs displaying the mean relative RAB11A transcript levels measured by qPCR (n = 3 biological replicates). P value are calculated with a two-tailed unpaired Student’s t test and indicated. Error bar represent mean ± s.d. **c-e**, Representative fluorescence micrographs of HeLa cells expressing HA-RAB11A treated with Torin, or Torin and BafA for 24 hours. Cells were co-immunostained for HA-RAB11A (green) and organelle markers (PEX14, FAM134B, LC3B) (magenta). Plot profiles were generated by scanning a line through the vesicles to show intensity values and distances in microns. Scale bar, 10 µm. **f**, Proposed model for autoxitus.

